# S2Q: An integrated platform for single-cell segmentation and quantitative image analysis

**DOI:** 10.64898/2026.12.25.776781

**Authors:** Zulfiqar Ahmad Khan, Abdelbasset Yabrag, Zarak Khan, Aftab Nadeem

## Abstract

Accurate cell segmentation is an important step towards quantitative microscopy image analysis, but translating segmentation results into reliable biological measurements remains a fragmented and often technically demanding process. Although generalist deep-learning models such as Cellpose-SAM and StarDist can segment cells across a wide range of imaging conditions, their output still needs to be corrected, quantified, evaluated and visualized using multiple separate programs, often requiring additional programming. Therefore, we developed S2Q (Segmentation to Quantification), a desktop application that integrates the entire workflow from cell segmentation to quantitative image analysis within a single graphical interface. S2Q segments images with Cellpose-SAM or StarDist, automatically pairs segmentation and measurement channels, and exports per-cell measurements. A correction editor included in the application combines pixel-level editing with Cellpose-SAM-assisted addition of missed cells, layers for other channels and time points, line-intensity profiles and intensity measurement using a single mask across several images. In addition, corrected masks can be used to fine-tune Cellpose-SAM or train StarDist models on user-provided images. S2Q automatically reserves held-out images for testing, applies early stopping, and makes trained models immediately available for segmentation. Model performance is then evaluated against pretrained models using standard instance- and pixel-level metrics, with bootstrap confidence intervals. The measurements, or any other table, can be turned into publication-ready figures with S2QPlotting, a gallery of 126 chart types with built-in statistical tests. Applied to DLD1 cells exposed to bacteria-free supernatant from *Bacillus cereus*, S2Q reproduced the NheABC-dependent loss of mitochondrial membrane potential at single-cell resolution and showed cell-to-cell heterogeneity that population averages hide. S2Q installs on Windows, macOS and Linux without any pre-installed software and requires no programming.

## Introduction

Computational image analysis has become central to quantitative cell biology(1, 2). These methods include Cellpose (3–5) and its most recent version, Cellpose-SAM, which builds on the Segment Anything foundation model (4–6). StarDist, which represents objects as star-convex polygons, performs particularly well on round objects, especially cell nuclei (7). Even so, single-cell quantification depends on more than a good segmentation model. Pretrained models still make errors when cell shape, density or imaging conditions differ from their training data, and these errors propagate into the extracted measurements (8, 9). In practice, the analysis is spread across many tools. Segmentation runs in Cellpose or StarDist, often through scripts. Masks are corrected in the Cellpose GUI, Fiji or QuPath (10, 11), and cells are measured in ImageJ or CellProfiler (12, 13). Proprietary microscopy files often have to be converted first, retraining a model and testing its accuracy require programming, and figures are produced in yet another program. Each hand-off costs time and introduces format conversions. It also makes it difficult to report the accuracy of the segmentation (14). What is still missing is a single application that covers the whole cycle, in which corrected masks become training data, retrained models are evaluated on held-out images, and the resulting measurements are compared statistically and plotted.

Here, we present S2Q, a desktop application that covers this cycle in one graphical interface. We first describe the design of S2Q and its segmentation and measurement pipeline for high-throughput image analysis. We then turn to the correction editor, including quantification across channels and time points, followed by model training and the built-in evaluation of segmentation accuracy. We then compare segmentation times with and without GPU acceleration and apply the complete cycle to single-cell quantification of mitochondrial membrane potential in DLD1 cells exposed to the NheABC tripartite toxin produced by *Bacillus cereus*. Finally, we describe statistical analysis and figure preparation with the integrated S2QPlotting gallery.

## Software design

S2Q is written in Python with a PyQt6 interface. Its processing code is kept separate from the interface, so every step can also be run without the graphical user interface (GUI) (**Figure 1A**). The pages of the sidebar follow the order of an analysis: Home, Segmentation, Correction, Training, Viewer, S2QPlotting and Tools. The sidebar also shows whether a GPU, Cellpose and StarDist are available, and it offers a switch between GPU and CPU (**Figure 1B and Supplementary Figure 1**). The software is straight forward to install. A Windows installer, a macOS application bundle and a self-extracting Linux installer install a conda distribution if none is present. They then create an isolated Python environment, install the PyTorch build that matches the NVIDIA driver (or a CPU or Apple-GPU build) and download all pretrained models. Optional components, namely StarDist/TensorFlow and the readers for microscopy formats, are installed last and do not prevent start-up if they fail.

**Figure 1.**
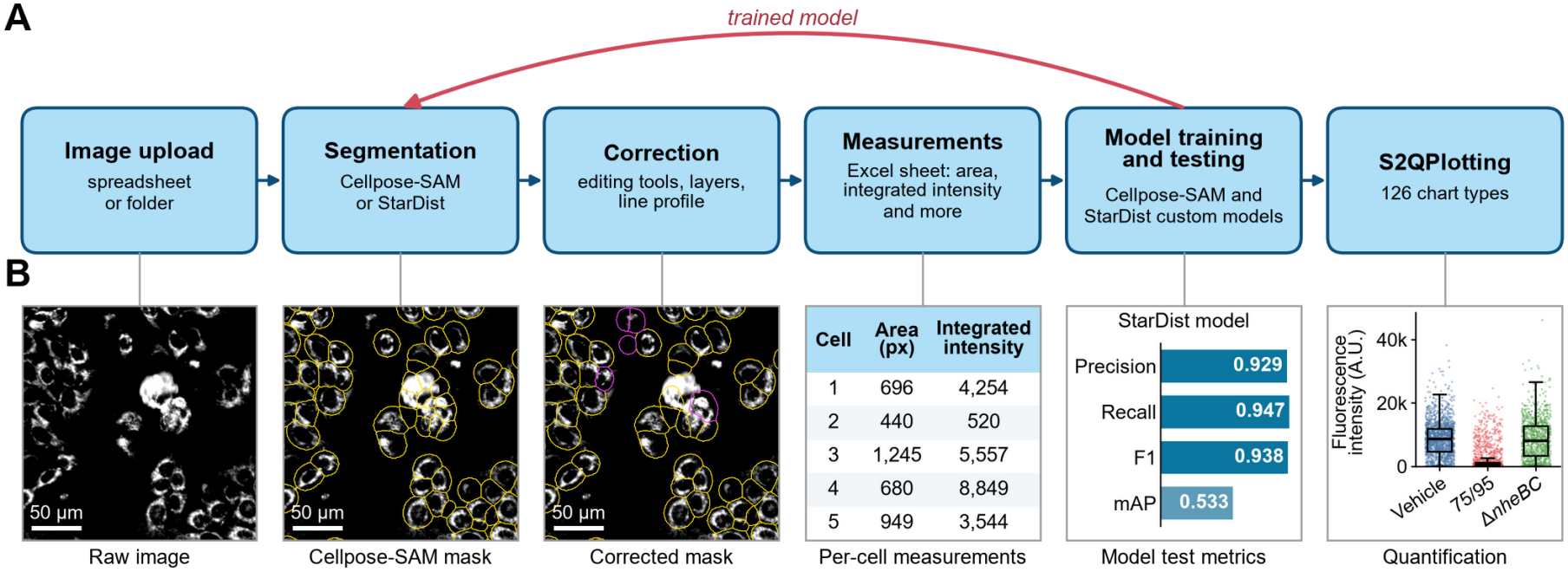
The S2Q workflow with example output. **(A)** The six steps of S2Q: image upload from a folder or an experiment spreadsheet; segmentation with Cellpose-SAM or StarDist; mask correction with editing tools, layers and line profiles; measurement into an Excel sheet of area, integrated intensity and further parameters; training and testing of custom Cellpose-SAM and StarDist models; and plotting in S2QPlotting (126 chart types). The arrow running from model training back to segmentation indicates that a trained model can be used for subsequent segmentation. **(B)** Example output of each step, taken from the DLD1 TMRM experiment of Figure 5. Left to right: TMRM image of Vehicle-treated DLD1 cells (Spark Cyto, 10×, greyscale, contrast adjusted for display); nuclei segmented with Cellpose-SAM on the Hoechst 33342 channel and grown by 10 px (yellow outlines); the same field after manual correction, with cells retained from the automatic mask in yellow and cells added or redrawn in magenta (IoU below 0.5 against the automatic mask); per-cell measurements of the first five cells (cell number, area in pixels, integrated intensity); test metrics of a StarDist model trained on RAW 264.7 macrophages and evaluated against Cellpose-SAM reference masks (precision 0.929, recall 0.947, F1 0.938 at IoU 0.5; mAP 0.533 over IoU 0.5–0.95); and integrated TMRM intensity per cell for the Vehicle, 75/95 and 75/95 *ΔnheBC* measured on the corrected masks (each point one cell; boxes show median and interquartile range, whiskers 1.5 × IQR; one field per condition). Scale bars, 50 µm.

### Segmentation and per-cell quantification

The Segmentation page processes either a folder of images or images selected from an experiment spreadsheet, which can be filtered by well, stage, channel and image type. Users can choose Cellpose-SAM, the single pretrained Cellpose 4 model (4), one of four pretrained StarDist models (7) or a custom model trained in S2Q (see below). The main thresholds can be adjusted, and a one-image preview shows the result and the time per image before a full run. Many experiments segment cells on one channel and quantify another. S2Q therefore pairs each segmentation image with its measurement image by reading well, timepoint, stage and type from the file names, and it reports the number of pairs found before processing starts (**Supplementary Figure 2A–G**). Every run writes a JSON file that records the software version, model, thresholds, channels, filters and device used.

After segmentation, each label mask is converted into per-cell measurements (**Supplementary Table 1 and Supplementary Figure 3A–B**). These are written to one Excel sheet per image and a summary workbook with one row per image, together with an overlay image in which each cell is numbered. Measurement names follow ImageJ conventions (12), so results can be compared directly with existing ImageJ-based workflows. Measurements are reported in pixels. When a pixel size is set in the correction editor, micrometer columns are added next to the pixel columns. The pixel size can be read from the file’s calibration or measured by the user against a scale bar.

**Interactive correction and quantification across channels and time points** S2Q includes a correction editor for the errors that pretrained models still make. The editing tools include a pencil, an eraser, outline-and-fill, a magic wand, deletion by click or rectangle, hole filling, clean-up filters, and an AI-assisted cell detection option that runs Cellpose-SAM (**Figure 2A**). The grow and shrink operations included in the tool change cell outlines without ever merging neighbouring cells. All edits can be automatically updated in the exported Excel sheet and can be undone (**Figure 2B**). Additionally, we have integrated the line-profile tool that plots the intensity of every channel along a drawn line, averaged over an adjustable line width and shaded where the line crosses cells (**Figure 2A**). The line-profile window reports summary statistics for each channel, which can be exported as a CSV file. The plot can be customized with user-defined channel names, line colours and axis labels. The plot can be saved as a publication-ready figure (**Figure 2A**). The editor also allows a mask to be carried forward between time points for correction and quantification of time-lapse images (**Supplementary Figure 4**).

**Figure 2:**
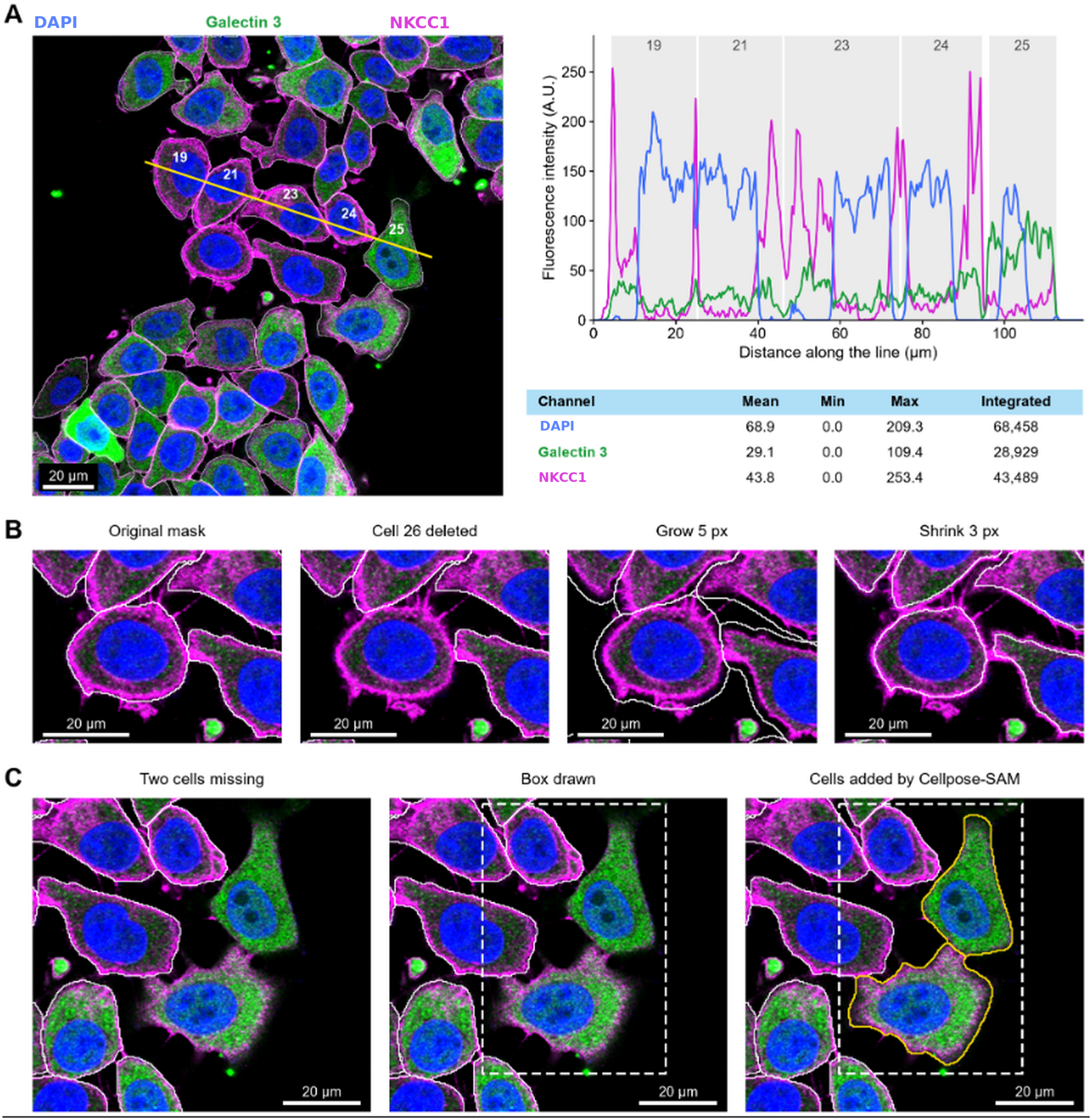
Interactive correction, line profiles and model-assisted addition of cells. **(A)** Left, merged confocal image showing the DAPI (blue, nucleus), Galectin 3 (green, cytoplasm) and the NKCC1 (magenta, cell membrane), acquired with a Leica SP8 and a 63×/1.40 oil objective, with the outlines of the 52 cells segmented with Cellpose-SAM through S2Q (white) and the line drawn for the profile (yellow). Right, the intensity of the three channels along that line (119.1 µm, line width 3 pixels): grey bands mark the parts of the line that lie inside segmented cells (cells 19, 21, 23, 24 and 25), and the table below reports the mean, minimum, maximum and integrated intensity of each channel along the line. **(B)** Editing operations applied with S2Q to the same mask, shown as cell outlines: the original mask, deletion of cell 26, growing all cells by 5 pixels (neighbouring cells meet but do not merge) and shrinking all cells by 3 pixels; each operation starts from the original mask. **(C)** Model-assisted addition of missed cells. Two cells were removed from the mask (left), a box was drawn around them (centre, dashed) and Cellpose-SAM added both cells back in one step (right), with an intersection over union of 0.99 and 0.98 relative to the original masks. Scale bars, 20 µm.

Adding missed cells is usually the slowest correction, and S2Q speeds it up with model-assisted tools (**Figure 2C**). The user activates the AI add-cell option and clicks on a missed cell, or draw a box around the object. If the model finds nothing, S2Q falls back to a brightness threshold. A second function adds every missed cell inside a box or area of interest in one step. In the confocal field shown in Figure 2, after two cells were removed from the mask, a single box drawn around them was sufficient for Cellpose-SAM to restore both, with an intersection over union of 0.99 and 0.98 relative to the original masks (**Figure 2C**).

### Training and validating custom models

Masks corrected in the editor are saved in a format that can be used directly for model training (**Figure 3A**). Users can fine-tune Cellpose-SAM or one of their own Cellpose models. Moreover, users can also train StarDist from scratch, from a pretrained model or from one of their own models. The image–mask pairs can be split into training and test sets, with a default of 80% for training and 20% for testing. To reduce computation, training includes early stopping with a default patience of 20 epochs, so that training ends once the loss stops improving.

**Figure 3:**
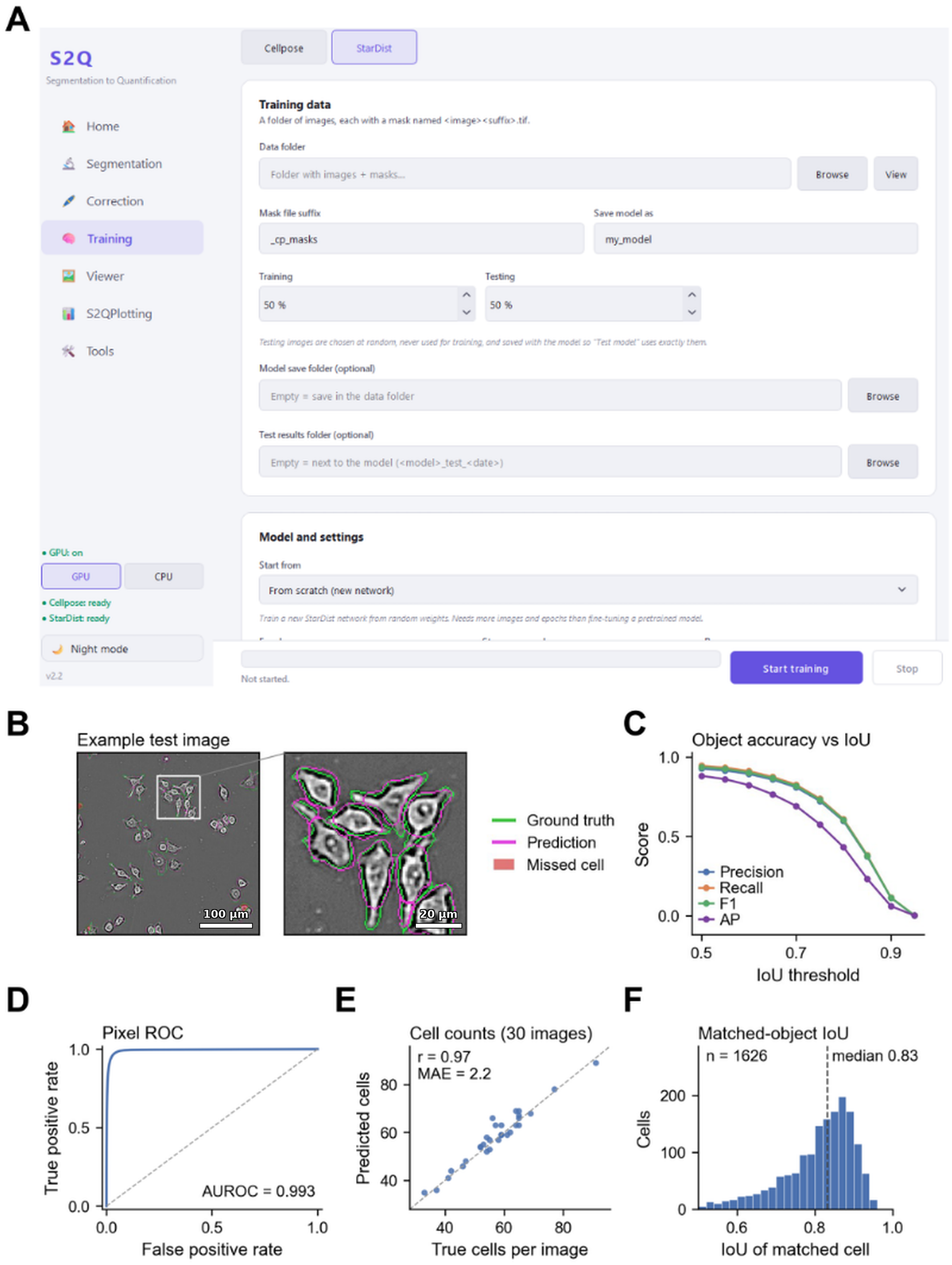
Training and evaluation of a custom model. **(A**) Training page showing the training-data folder, the mask suffix, the training/test split (here 50%/50%) and the choice of starting model (here training from scratch). **(B**–**F)** ‘Test model’ output for a StarDist model trained on images of RAW 264.7 macrophages (Spark Cyto, Tecan) and evaluated on 30 held-out 512 × 512-pixel images that were not used for training. Reference masks were generated with Cellpose-SAM in S2Q rather than drawn by hand, so the metrics report agreement with those masks; the pretrained model is compared with the trained model in Supplementary Figure 5. **(B)** Example test image with an enlarged region (green, ground-truth outline; magenta, predicted outline; red fill, missed ground-truth cell at IoU 0.5). Scale bars, 100 µm or 20 µm for inset. **(C)** Precision, recall, F1 and AP (TP/(TP + FP + FN)) versus IoU threshold, with objects pooled over the 30 test images. **D**) Pixel ROC curve calculated from the per-pixel cell probability (AUROC, area under the curve; dashed line, chance). **E**) Predicted versus true cell counts per image (n = 30; dashed line, identity; r, Pearson correlation; MAE, mean absolute error). **F**) Histogram of the IoU of the 1,626 ground-truth cells matched at IoU ≥ 0.5 (bin width 0.02; dashed line, median).

Segmentation accuracy is rarely reported in biological studies (8, 9), partly because computing it requires dedicated code. S2Q therefore includes a ‘Test model’ function, which runs the trained model, and optionally the starting model, on the held-out images. Objects are matched by intersection over union (IoU), as previously reported for the Cellpose and StarDist (3, 7). S2Q reports average precision, precision, recall and F1 at IoU 0.5 and 0.75, with a mean average precision over IoU 0.50–0.95 (15). The software also reports pixel-level Dice, Jaccard, sensitivity and specificity, the areas under the pixel-level ROC and precision–recall curves, and agreement in cell counts. Each metric is reported with a 95% bootstrap confidence interval. The results folder contains tables in csv format, figures in PNG and SVG formats, and overlays of the predicted and reference object outlines (**Figure 3B–F**).

To demonstrate the test, we trained a StarDist model on images of RAW 264.7 macrophages acquired with the Spark Cyto imaging system (Tecan), using reference masks generated with Cellpose-SAM in S2Q, and evaluated it on 30 held-out 512 × 512-pixel images that were not used for training (**Figure 3B–F**). At an IoU threshold of 0.5, the model detected 1,626 of the 1,717 cells in the reference masks, with a precision of 0.93, a recall of 0.95 and an F1 score of 0.94 (95% CI 0.93–0.95), corresponding to an AP of 0.88 (95% CI 0.86–0.90) (**Figure 3C**). Accuracy declined as the matching criterion became stricter, to an AP of 0.58 at IoU 0.75, giving a mAP over IoU 0.50–0.95 of 0.53 (95% CI 0.51–0.55). At the pixel level, the Dice coefficient was 0.90 (95% CI 0.89–0.90) and the area under the ROC curve 0.993 (**Figure 3D**). Predicted and true cell counts per image agreed closely (Pearson r = 0.97; mean absolute error 2.2 cells per image, or 3.9% of the true count on average) (**Figure 3E**), and correctly detected cells overlapped their annotations with a median IoU of 0.83 (**Figure 3F**). For the current data training ran for the full 100 epochs without being stopped early. The pretrained StarDist 2D_versatile_fluo model, applied to the same held-out images, reached an F1 of 0.39 and an AP of 0.24 at IoU 0.5, and over-segmented the fields, indicating that training a model in S2Q on these phase-contrast images substantially improved performance (**Supplementary Figure 5**). Taken together, these results show that a custom StarDist model can be trained and evaluated entirely within S2Q.

### Segmentation with and without GPU acceleration

S2Q uses an NVIDIA GPU when one is available, and the sidebar lets the user switch to the CPU. To quantify what the GPU contributes, we timed segmentation of the Hoechst 33342 channel with both engines on the same workstation, on the CPU (Intel Xeon w5-2445, 20 threads) and the GPU (NVIDIA RTX A4000, 16 GB). In addition to the 512 × 512-pixel confocal image, we timed a 2048 × 2048-pixel mosaic of 4 × 4 copies of the same field, representing a larger camera image. Cellpose-SAM gained most from the GPU: the median time per image fell from 6.04 to 0.446 s for the confocal field (13.5-fold) and from 70.4 to 4.62 s for the mosaic (15.2-fold) **(Figure 4A-B)**. StarDist, a much smaller network, was faster than Cellpose-SAM on either device but gained less from the GPU, from 0.161 to 0.107 s (1.5-fold) and from 1.28 to 0.629 s (2.0-fold). The smaller GPU gain for StarDist can partly be explained by its non-maximum-suppression step, which turns predicted polygons into objects and runs on the CPU in both cases. For both engines and image sizes, every object found on the CPU had a match on the GPU (F1 score 1.00 at an intersection-over-union (IoU) threshold of 0.5; mean IoU of matched objects at least 0.999). The two engines agreed less closely with each other: Cellpose-SAM found 38 nuclei and StarDist 40, of which 35 matched (F1 score 0.90) **(Supplementary Figure 6)**. On Windows, GPU support for StarDist depends on the TensorFlow version. TensorFlow 2.10 is the last release with GPU support on native Windows, and later releases, which a standard installation obtains, run StarDist on the CPU. For StarDist, CPU processing may therefore be sufficient in practice, whereas for Cellpose-SAM a GPU shortens the segmentation of a hundred camera-sized images from two hours to about eight minutes. Taken together, Cellpose-SAM benefits much more from a GPU than StarDist does.

**Figure 4:**
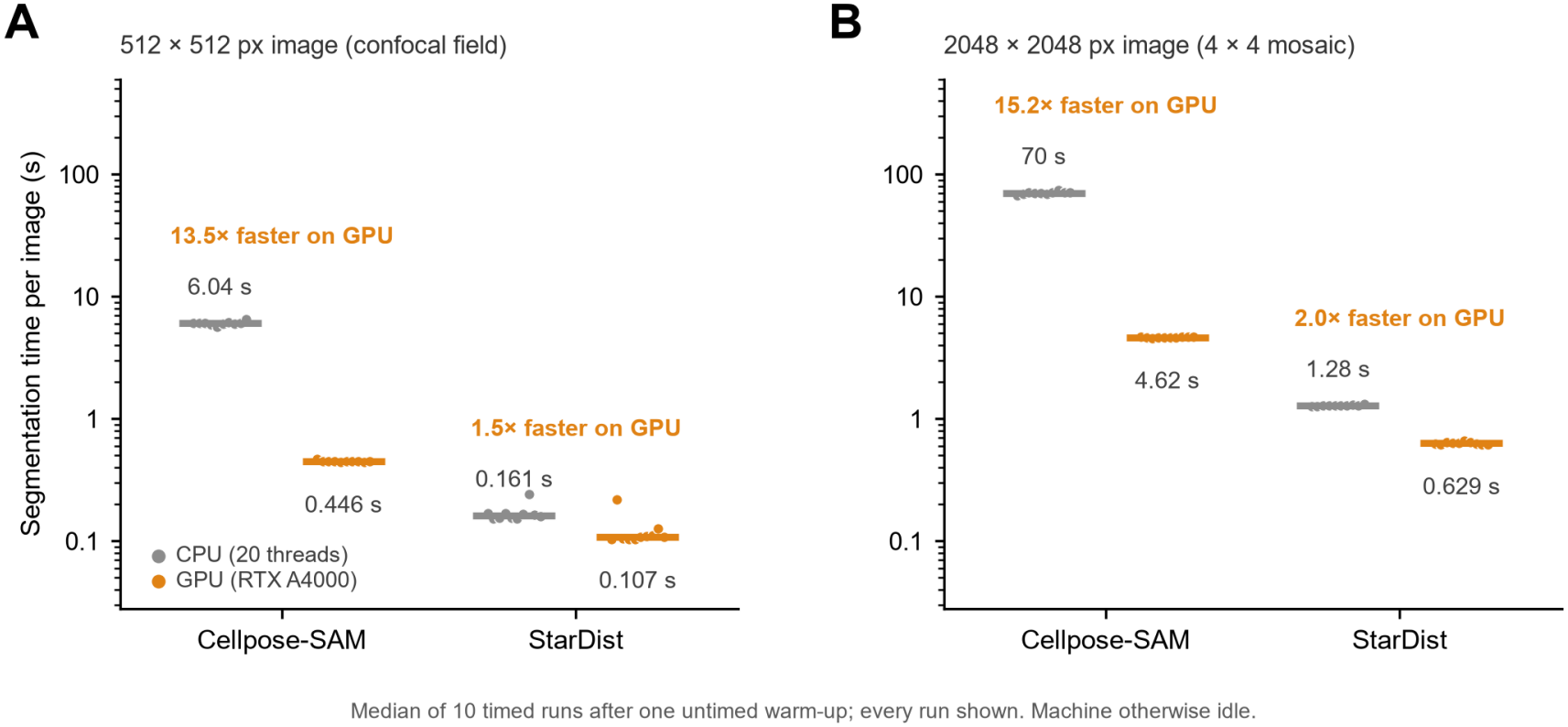
Segmentation time with and without GPU acceleration. **(A-B)** Time to segment one image with Cellpose-SAM and StarDist on the CPU (grey; Intel Xeon w5-2445, 20 threads) and on the GPU (orange; NVIDIA RTX A4000) for the 512 × 512-pixel confocal image, shown in Supplementary Figure 6. **(A)** and a 2048 × 2048-pixel mosaic of 4 × 4 copies of it **(B)**. Points, individual runs after one untimed warm-up run (n = 10); horizontal lines, medians, with the median time below or above each group; values in orange, fold reduction of the median time on the GPU. The time axis is logarithmic.

### Integrated plotting and statistics: S2QPlotting

To bring segmentation and data analysis into one tool, we implemented the chart types of SRplot in S2Q as “S2QPlotting” (16). The plots are implemented locally, so all data stay on the user’s computer (**Supplementary Figure 7**). The chart types range from bar, line, area, pie and proportion charts to distribution plots such as box, violin and raincloud plots. They also cover scatter and correlation plots, heatmaps, clustering and principal component analysis, and clinical plots such as Kaplan–Meier, ROC and forest plots. Further families include set and flow diagrams such as Venn, UpSet, Sankey and chord diagrams, transcriptome and enrichment plots, and genome and sequence plots. Any CSV, TSV, text or Excel table can be plotted, including S2Q’s own measurement sheets. Each chart type comes with example data that show the expected table layout. An automatic text-fitting step keeps labels readable at any figure size, and figures are exported as PNG, TIFF, SVG, PDF or JPG at 300 dpi by default. Measurements can therefore go from segmentation to a finished figure without leaving the application.

Each chart type is linked to the statistical tests that suit its data. For plots that compare groups, such as box, violin, raincloud and bar plots, S2QPlotting offers Student’s and Welch’s t-tests, the Mann–Whitney U test, one-way and Welch’s ANOVA and the Kruskal–Wallis test and, when the same cells or subjects are measured repeatedly, the paired t-test, the Wilcoxon signed-rank test, repeated-measures ANOVA and the Friedman test. Tests of three or more groups are followed by post hoc comparisons (Tukey’s HSD, Games–Howell, Dunn’s or Dunnett’s test, or pairwise tests with Holm or Bonferroni correction). Two-factor designs are analysed with two-way ANOVA or the Scheirer–Ray–Hare test, scatter plots with Pearson, Spearman or Kendall correlation and linear regression, single distributions with normality tests and one-sample tests, counts and contingency tables with chi-square, G and Fisher’s exact tests, and survival curves with the log-rank test. An automatic mode checks normality and equality of variances and chooses a parametric or non-parametric test accordingly, and states which test it chose and why (**Supplementary Figure 8A, C**). The results, with effect sizes and descriptive statistics, are shown below the plot and can be exported as CSV or Excel files, and significant pairs can be marked on the figure with brackets and asterisks or p-values. For every chart type, the colours, axis labels, tick labels, axis ranges, tick spacing and marker size can be edited, and a chosen range of table rows can be plotted. As an example with S2Q measurements, the integrated nuclear intensity of 117 DLD1 nuclei, segmented with Cellpose-SAM, correlated with nuclear area (Pearson r = 0.66, R² = 0.44, p < 0.0001; **Supplementary Figure 8B**).

### Single-cell quantification of mitochondrial membrane potential

To test the complete cycle on a published biological question, we re-analysed Spark Cyto images from our recent study of the *Bacillus cereus* NheABC tripartite toxin (17). DLD1 cells were pre-stained for 30 min with TMRM and Hoechst 33342. The labelled cells were exposed to LB (10%) that was used as a Vehicle or bacteria-free supernatants (10%) collected from either the wild-type *B. cereus* (75/95) or the mutant strain lacking NheB and NheC components of the NheABC tripartite toxin (75/95 Δ*nheBC*) for 60 min. Nuclei were segmented in S2Q with Cellpose-SAM on the Hoechst channel, the masks were corrected in the editor and grown by 10 pixels (6.9 µm) to include the perinuclear mitochondria, and the integrated TMRM intensity of every cell was measured using the masks on the TMRM channel (**Figure 5A**). Supernatant of the wild-type strain almost abolished TMRM staining. The median integrated TMRM intensity per cell fell from 8,577 arbitrary units (A.U.) in Vehicle-treated cells (n = 1,496) to 333 A.U. (n = 1,617), whereas cells treated with the 75/95 *ΔnheBC* supernatant retained a median of 7,996 A.U. (n = 1,002). The per-cell values were plotted as a distribution plot (**Figure 5B**), a box plot (**Figure 5C**) and a violin plot (**Figure 5D**) using S2QPlotting.

**Figure 5:**
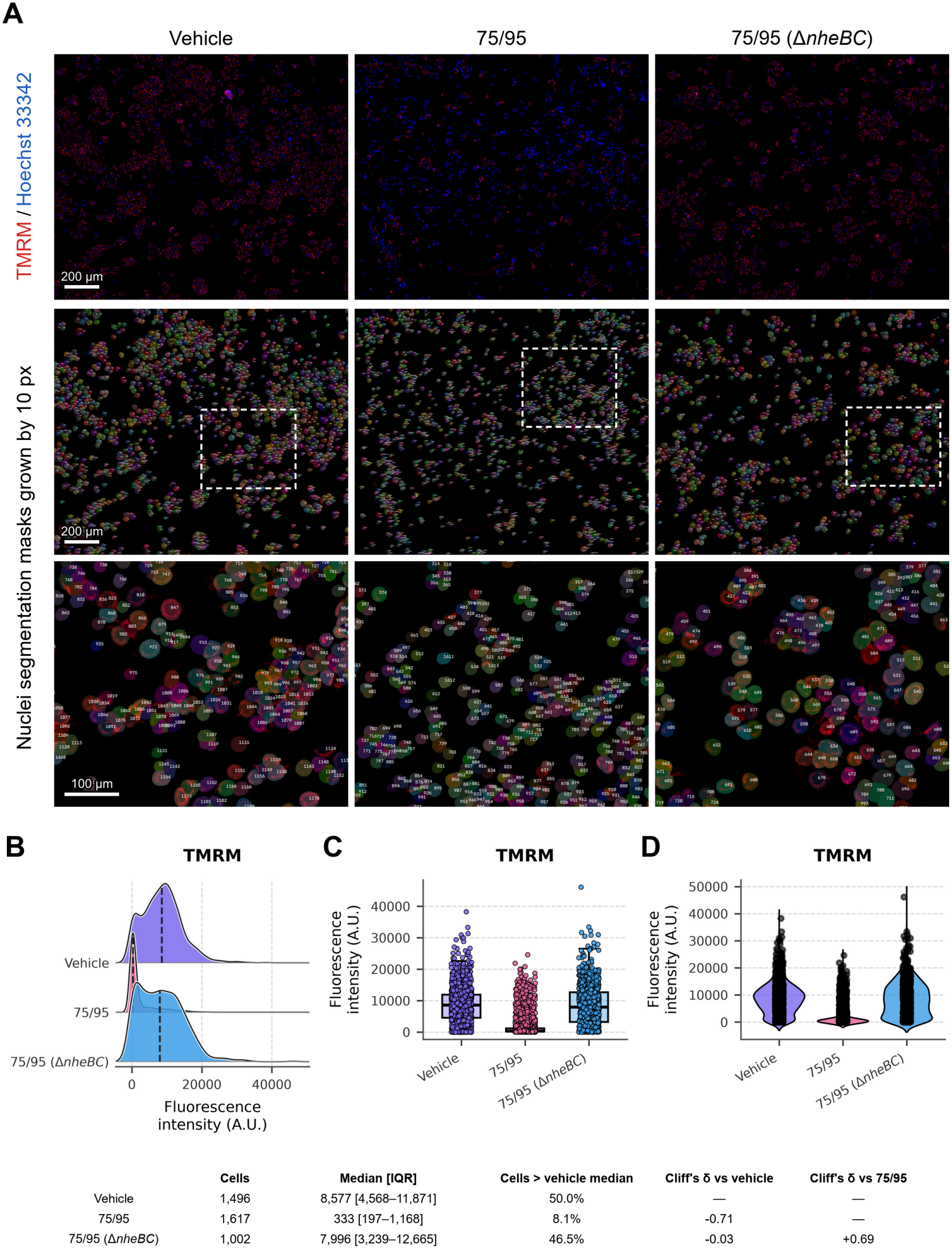
Single-cell quantification of mitochondrial membrane potential with S2Q. DLD1 cells were treated for 60 min with sterile LB medium (Vehicle), with bacteria-free supernatant of *B. cereus* 75/95, or with supernatant of the isogenic Δ*nheBC* mutant, and stained with TMRM (red) and Hoechst 33342 (blue). **(A)** Top, merged TMRM/Hoechst fields, shown with identical display settings; middle, the S2Q overlay after segmentation of the Hoechst channel with Cellpose-SAM, manual correction in the editor and growing of all masks by 10 pixels (6.9 µm), with every cell coloured and numbered; bottom, enlargement of the boxed region (dashed). Scale bars, 200 µm (top and middle) and 100 µm (bottom). **(B–D)** Integrated TMRM intensity per cell, plotted in S2QPlotting. (B) Distribution plot, with the median of each condition (dashed line). **(C)** Box plot with every cell overlaid. n = 1,496 (Vehicle), 1,617 (75/95) and 1,002 (75/95 Δ*nheBC*) cells from the images acquired with the Spark Cyto imaging system (Tecan). **(D)** Violin plot with every cell overlaid. n = 1,496 (Vehicle), 1,617 (75/95) and 1,002 (75/95 Δ*nheBC*) cells. Medians [interquartile range] were 8,577 [4,568–11,871] A.U. (Vehicle), 333 [197–1,168] A.U. (75/95) and 7,996 [3,239– 12,665] A.U. (75/95 *ΔnheBC*); 8.1% of cells treated with wild-type supernatant and 46.5% of cells treated with (75/95 *ΔnheBC*) supernatant lay above the median of the Vehicle condition (Cliff’s δ = −0.71 and −0.03 versus Vehicle).

## Discussion

Here we have shown that S2Q brings the complete cycle of single-cell analysis into one application that requires no programming. The tool runs segmentation with Cellpose-SAM or StarDist, through interactive and model-assisted correction and calibrated measurement across channels and time points, to model retraining and accuracy evaluation with standard metrics. It ends with statistical analysis and plotting in S2QPlotting. Fiji and QuPath offer broad analysis functions but usually need scripting for batch processing and model evaluation (10, 11), and Toggle-Untoggle offers lightweight verification of Cellpose masks (14). S2Q links these steps together, and its run-settings files, ImageJ-compatible measurement names and accuracy reports make each step traceable and reproducible. We also integrated a Tools page that includes an Image Enhancer where users can denoise, subtract uneven background, boost contrast, sharpen or upsample images, either one image at a time with a before-and-after preview or a whole folder at once, and its channel check reports, for every well and stage, which channel images are present or missing before a batch run starts. The page also lists the pretrained Cellpose and StarDist models with their intended uses, opens the Cellpose GUI in the same environment and verifies the installation, including whether the GPU works, which makes problems with images or installation easier to find before an analysis.

Within a single S2Q session — segmentation of nuclei with Cellpose-SAM, correction in the editor, growing the masks by 10 pixels, measurement of a second channel and plotting —we recovered the NheABC-dependent collapse of mitochondrial membrane potential that we described previously from population measurements (17). The single-cell view adds information that population averages hide: the response was graded rather than all-or-none, and a subpopulation of cells (8.1 %) retained integrated TMRM above the median of the vehicle condition even in the presence of wild-type supernatant, compared with 46.5% after treatment with the 75/95 *ΔnheBC* supernatant, whereas the 75/95 *ΔnheBC* supernatant left the distribution close to that of vehicle-treated cells. Measuring every cell, rather than the field as a whole, is what makes such heterogeneity visible, and in S2Q it requires no scripting.

The single-cell data shown here come from one field per condition, so they illustrate what the workflow measures rather than establishing the reproducibility of the effect, which we reported previously from population measurements. S2Q has several limitations. Manual correction can introduce user-dependent bias, so corrections within an experiment should be made systematically, ideally by one analyst who is blinded to the experimental conditions (14). Spatial calibration and native microscopy formats are currently available only in the correction editor, whereas the batch pipeline reads ordinary image files and reports measurements in pixels. Segmentation is limited to two-dimensional images, and time-lapse data are corrected one time point at a time; a corrected mask can be carried forward to the next time point, but cells are not tracked. With current TensorFlow releases, StarDist runs on the CPU on Windows, but our timings show that this costs less than a factor of two, whereas Cellpose-SAM runs thirteen to fifteen times faster on a GPU (**Figure 4**). S2QPlotting draws the results of analyses such as enrichment but does not run them. Looking ahead, natural extensions of S2Q are calibration and native formats in the batch pipeline, volumetric segmentation and cell tracking.

S2Q brings segmentation, correction, calibrated measurement, model training, accuracy evaluation, statistics and figure preparation into a single desktop application that installs without pre-existing software and requires no programming. Each step feeds the next: masks corrected in the editor become training data, retrained models are tested on held-out images with instance- and pixel-level metrics and bootstrap confidence intervals, and the resulting per-cell measurements are plotted and analysed in the same window. Because every run records its software version, model, thresholds and device, an analysis carried out in S2Q can be reported and repeated as it stands. Applied to DLD1 cells exposed to *Bacillus cereus* supernatant, this cycle recovered the NheABC-dependent collapse of mitochondrial membrane potential and resolved the cell-to-cell variation that population averages conceal. We expect S2Q to be most useful where quantitative imaging is routine, but programming is not, and in future we aim to extend it towards volumetric segmentation and cell tracking.

## Material and Methods

S2Q is implemented in Python 3.11. The interface uses PyQt6. Segmentation uses Cellpose (version 4.0 or later) on PyTorch (version 2.0 or later) and StarDist on TensorFlow. Image processing and measurement use scikit-image, OpenCV, NumPy and SciPy (18). Microscopy files are read with bio io and its format plugins, with tiff file as a fallback. Tables are written with pandas, open pyxl and Xlsx Writer, all figures are drawn with matplotlib, and statistical tests are computed with SciPy. Training and evaluation run as separate processes launched from the interface. If needed, the installers set up Miniforge and create a dedicated conda environment. They then install the PyTorch build that matches the CUDA version supported by the NVIDIA driver (or a CPU or Apple-GPU build) and download the pretrained models.

### Segmentation with Cellpose-SAM or StarDist

Images were segmented with the built-in Cellpose-SAM model (’cpsam’) (4) or with a fine-tuned model. The default settings were a flow threshold of 0.4, a cell-probability threshold of 0.0 and automatic diameter estimation. Additionally, images were segmented with a pretrained or custom StarDist2D model (7), with default thresholds of 0.5 for object probability and 0.4 for non-maximum suppression. Label masks were saved as 16-bit TIFF files named <IMAGE>_cp_masks.tif.

### Quantification

Measurements were calculated with scikit-image regionprops from each label mask and the corresponding intensity image (**Supplementary Table 1**). Integrated density was calculated as mean gray value × area, circularity as 4π × area/perimeter², solidity as area/convex-hull area and area fraction as area/bounding-box area. The axes of the fitted ellipse were derived from the second moments of each object, with angles reported in the ImageJ convention. Feret’s diameter was the maximum caliper diameter, and the centre of mass was the intensity-weighted centroid. Skewness and kurtosis were calculated from the pixel intensities of each cell.

With a pixel size *k* (µm per pixel), lengths and coordinates were multiplied by *k* and areas by *k*². The pixel size was read from ImageJ or OME calibrations that state a length unit, entered by the user, or derived from a line of known length.

For each cell and each image channel, the integrated intensity was the sum of the original pixel values inside the cell. When background subtraction was selected, the background was the median of all pixels outside cells, and the corrected integrated intensity was calculated as integrated intensity − area × background.

### Mask correction

Cells were grown with scikit-image expand_labels, which assigns each background pixel within the chosen distance to the nearest cell (19). To add a single cell, Cellpose-SAM was first run on the user’s box padded by 100% of its size. If this failed, it was run on the same crop with the expected diameter set from the box size, and then on the box padded by 200%. Only if all model-based attempts failed was an Otsu threshold applied within the box. In each case, the object covering the most unassigned pixels was kept. To add all missed cells in an area, Cellpose-SAM was run once on the area padded by 25%. An object was added when its centre lay inside the area, at least half of its pixels were unassigned, and it covered at least 20 unassigned pixels.

### Model training

Image–mask pairs were split into training and test sets with a fixed random seed (80%/20% by default), and the split was saved with each model.

By default, Cellpose models were fine-tuned for 100 epochs with a learning rate of 1 × 10⁻⁵, a weight decay of 0.1 and a batch size of 1. In addition, StarDist models by default were trained for 100 epochs with 100 steps per epoch, 256 × 256-pixel patches and 32 rays, using 10% of the training images for validation. Early stopping used a default patience of 20 epochs (20). For Cellpose, the training loss was averaged over the last five epochs, ignoring the first ten epochs, during which the learning rate warms up. Training stopped when this smoothed loss had not decreased by at least 0.5% for the patience period, and the network at that epoch was saved. For StarDist, the validation loss was monitored with a minimum improvement of 1 × 10⁻⁴, and the best weights were restored at the end of training.

The StarDist model evaluated in this study was trained on 512 × 512-pixel tiles of RAW 264.7 macrophages acquired with the Spark Cyto imaging system (Tecan), cut from one field in each of three wells. Reference masks for training and testing were generated with Cellpose-SAM in S2Q and were not drawn by hand. The model was trained from scratch. The image–mask pairs were split 50% / 50% into training and test sets, and the 30 test images were used neither for training nor for validation. Training used the default StarDist settings given above. The validation loss decreased from 2.25 after the first epoch to a minimum of 0.29 at epoch 97, so early stopping did not end training, and the model was trained for the full 100 epochs.

### Quantification of segmentation quality

As in Cellpose and StarDist (3, 7), predicted masks were matched one-to-one to ground-truth masks by IoU using the Hungarian algorithm (21). A match with IoU ≥ *t* counted as a true positive (TP), an unmatched prediction as a false positive (FP) and an unmatched ground-truth mask as a false negative (FN). Average precision was calculated as AP = TP/(TP + FP + FN). Precision, recall and F1 were calculated at IoU 0.5 and 0.75, and mAP was the mean of AP over IoU 0.50–0.95 in steps of 0.05. Panoptic quality at IoU 0.5 was the sum of matched IoUs divided by TP + ½FP + ½FN (15). Count agreement was assessed as the count error and the Pearson correlation between true and predicted counts per image. Pixel-level Dice, Jaccard, sensitivity and specificity treated all pixels inside any cell as positive. ROC and precision–recall curves were calculated from the per-pixel cell probability of the model. Objects were pooled across images, and 95% confidence intervals were obtained from 1000 bootstrap resamples of test images (22). The performance of the StarDist model trained in the current study was evaluated on 30 test images.

### Single-cell quantification of mitochondrial membrane potential

DLD1 cells (10,000 cells/well) were seeded overnight in a 96-well plate at 37°C in the presence of 5% CO_2_. The next day cells were stained with mitochondrial potential dye TMRM (100 nM) and Hoechst 33342 (2 µM) for 30 min, followed by treatment with bacteria-free supernatant collected from the overnight growth culture of *B. cereus* 75/95 or of the isogenic Δ*nheBC* mutant, or with sterile Lysogeny broth (LB) medium for 60 min. Images were captured with the Spark Cyto imaging system (Tecan) using the 10× objective, which gives a pixel size of 0.69 µm. Nuclei were segmented in S2Q with Cellpose-SAM on the Hoechst channel with default thresholds, the masks were grown by 10 pixels (6.9 µm) in every condition, and the integrated density of every cell in the TMRM channel was measured with ‘Measure mask on images’ without background subtraction.

### Confocal microscopy

To investigate mitochondrial morphology, DLD1 cells (1 × 10⁴ cells/well) were seeded overnight in an 18-well, glass-bottom chamber slide (µ-Slide, ibidi) and incubated at 37 °C. The following day cells were fixed with paraformaldehyde and permeabilized with 0.25% Triton X-100 in PBS. The samples were then incubated overnight at 4 °C with anti-Galectin 3 (BD Biosciences, # 555988; 1:100 dilution in 5% FCS-PBS) or anti-NKCC1 (Proteintech, #13884-1-AP; 1:100 dilution in 5% FCS-PBS) antibodies and washed three times with PBS. After washing, the cells were incubated with Alexa488- or Alexa555-conjugated secondary antibodies (Thermo Fisher, 1:200) for 1 h at room temperature. Nuclei were counterstained with DAPI (Sigma Aldrich, 1 µg/mL 5% FCS-PBS) for 5 min and washed three times with PBS. Images were acquired using a Leica SP8 inverted confocal system (Leica Microsystems).

For TMRM staining, DLD1 cells (1 × 10⁴ cells/well) were seeded overnight in an 18-well, glass-bottom chamber slide (µ-Slide, ibidi) and incubated at 37 °C. The following day, the cells were stained with TMRM (100 nM) and Hoechst 33342 (2 µM). Images were acquired using a Leica SP8 inverted confocal system (Leica Microsystems). Confocal microscopy images were segmented with either Cellpose-SAM or StarDist.

### Figure preparation and statistical analysis with S2QPlotting

Charts from the SRPlots are implemented within S2Q (16). After drawing, an automatic text-fitting step works in screen units on the drawn figure: it rotates, wraps, shrinks or thins tick labels, separates overlapping annotations and keeps all text inside the figure. Figures are saved at 300 dpi by default. The data presented in the current study are plotted in S2QPlotting as a distribution plot, a box plot with all data points and a violin plot with all data points.

Statistical tests were computed with SciPy (18). In the automatic mode, normality was assessed in each group with the Shapiro–Wilk test and equality of variances with the Brown–Forsythe (median-centred Levene) test, at the chosen significance level (α = 0.05 by default). Two groups were compared with Student’s t-test when the data were normal with equal variances, with Welch’s t-test when the variances differed and with the Mann–Whitney U test otherwise. Three or more groups were compared with one-way ANOVA followed by Tukey’s HSD, with Welch’s ANOVA followed by the Games–Howell test, or with the Kruskal–Wallis test followed by Dunn’s test with Holm correction. Repeated measures were analysed with repeated-measures ANOVA with the Greenhouse–Geisser correction or with the Friedman test, each followed by Holm-corrected paired tests, and two-factor designs with a type II two-way ANOVA or the Scheirer–Ray–Hare test. Effect sizes were reported as Hedges’ g, η², ε², partial η², Kendall’s W or Cramér’s V, as appropriate. Tests not available in SciPy (Welch’s ANOVA, the Games–Howell and Dunn tests, repeated-measures and two-way ANOVA) were implemented in S2Q and verified against SciPy (18).

### Benchmarking of GPU acceleration

Segmentation times were measured on a workstation running Windows 11 (version 25H2) with an Intel Xeon w5-2445 processor (10 cores, 20 threads), 64 GB of RAM and an NVIDIA RTX A4000 GPU with 16 GB of memory. Cellpose-SAM was run through the S2Q segmentation module with Cellpose 4 on PyTorch 2.12 (CUDA build), and the device was selected with the S2Q GPU/CPU switch; PyTorch used 20 CPU threads. StarDist was run through the S2Q StarDist module with the 2D_versatile_fluo model on TensorFlow 2.10.1, the last release with GPU support on native Windows, with CUDA 11 and cuDNN 8.9 runtime libraries; for the CPU run the GPU was hidden with CUDA_VISIBLE_DEVICES=-1. Settings were the S2Q defaults given above. Each condition began with one untimed run, after which each image was timed with a wall-clock timer (ten runs) on an otherwise idle workstation, with the GPU synchronised before and after each Cellpose-SAM run. Masks obtained on the CPU and GPU were compared by matching objects one-to-one on IoU with the Hungarian algorithm (21) and counting matches with an IoU of at least 0.5.

### Image enhancement

The optional Image Enhancer applies background subtraction, denoising, contrast-limited adaptive histogram equalisation (23), sharpening and 2× upsampling, in that order, to images scaled to the range [0, 1].

### AI-assisted software development

Claude Opus 5.5 (Anthropic) was used as a programming assistant during the development of S2Q, supporting code implementation, debugging and refinement. The authors directed the development process, reviewed and modified the AI-assisted code, and retained responsibility for the final implementation and its reported results. The source code and experimental configurations are publicly available to support reproducibility.

## Data availability

S2Q (version 2.2) is available at https://github.com/zulfiqarahmadkhan/S2Q under the BSD 3-Clause license, together with Windows, macOS and Linux installers and a user guide. The macrophage images used for training the StarDist model and the corresponding analysis of the trained model is available on Zenodo with the doi:10.5281/zenodo.25136145. The per-cell measurement tables, the images and masks behind every figure are deposited with this manuscript in the huggingface: https://huggingface.co/datasets/aftabnadim/S2Q-segmentation-data. The video tutorials associated with the tool can be access through huggingface: https://huggingface.co/datasets/aftabnadim/S2Q_video_tutorials. The exact version of S2Q used here is tagged in the repository.

## Acknowledgments

A.N. received support from the Swedish Research Council (2022–04779) and the Kempe Foundations (JCSMK23-0138 and JCSMK261-0058). We also acknowledge the facilities and technical assistance of the Umeå Core Facility Electron Microscopy (UCEM) and the Biochemical Imaging Center (BICU), Umeå University, a part of the National Microscopy Infrastructure NMI (VR-RFI 201600968 and VR-RFI 2019–00217). We thank Devendra Kumar Maurya for his suggestions to improve the segmentation strategies introduced in the tool.

## Declaration of generative AI and AI-assisted technologies in the manuscript preparation process

During the preparation of this work the authors used Claude Opus 5.5 (Anthropic) to improve readability and check grammar. The authors reviewed and edited the content as needed and take full responsibility for the content of the published article.

