## Supplementary Information for "S2Q: An integrated platform for single-cell segmentation and quantitative image analysis"

*[1]Department of Computing Science, Umeå University, Umeå, Sweden*
*[2]Department of Molecular Biology, Umeå University, Umeå, Sweden*
*[3]Umeå Centre for Microbial Research (UCMR), Umeå University, Umeå, Sweden*
*[4]Renegade Furniture Group, Islamabad, Pakistan*
***Corresponding Author:** Aftab Nadeem (aftab.nadeem@umu.se)*

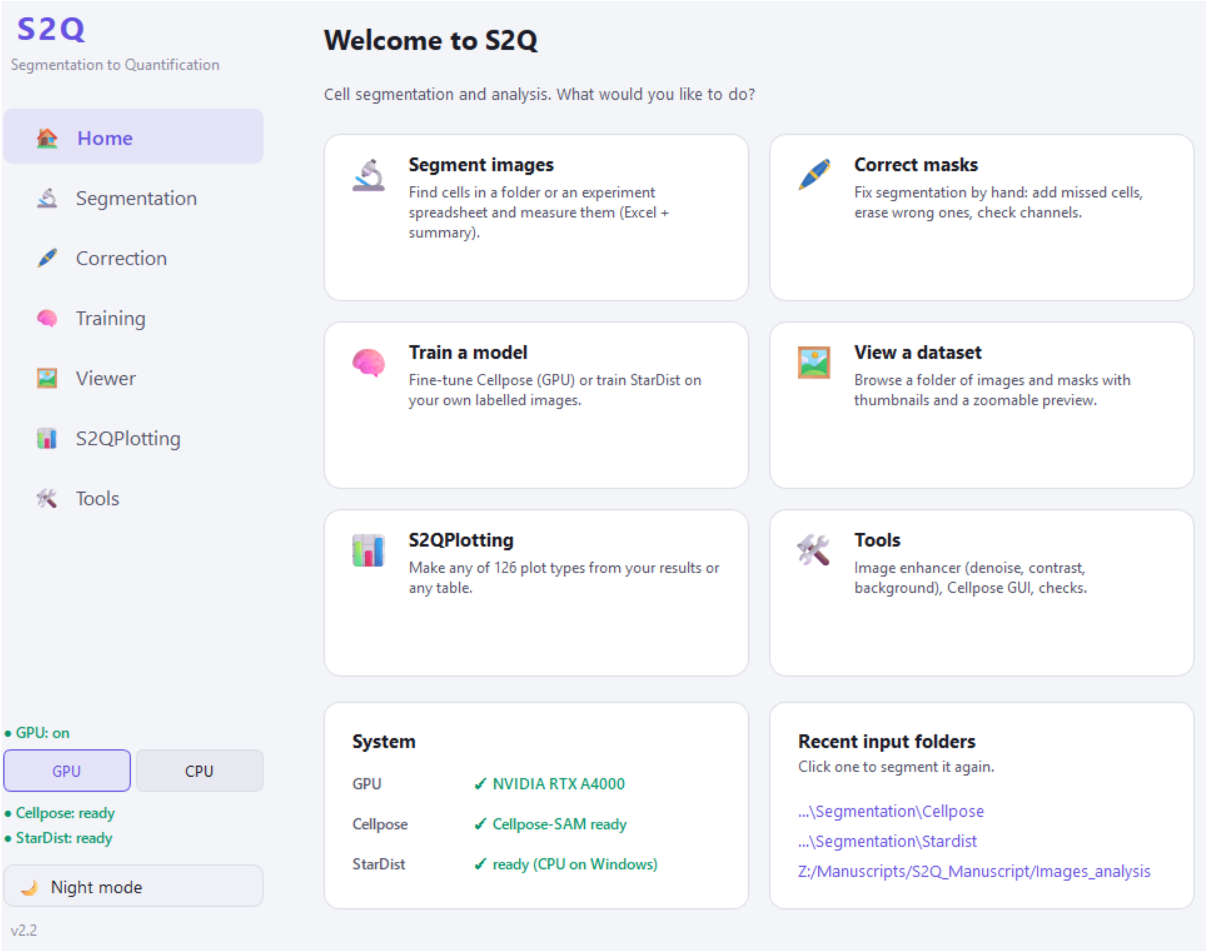


**Supplementary Figure 1: Home page of S2Q.**
The sidebar follows the sequence of an analysis (Home, Segmentation, Correction, Training, Viewer, S2QPlotting and Tools); the cards open the main steps, and the System panel reports whether a GPU, Cellpose and StarDist are available (here an NVIDIA RTX A4000, with StarDist on the CPU under Windows). The GPU/CPU switch and the status indicators are shown at the bottom of the sidebar; recently used input folders can be segmented again with one click.

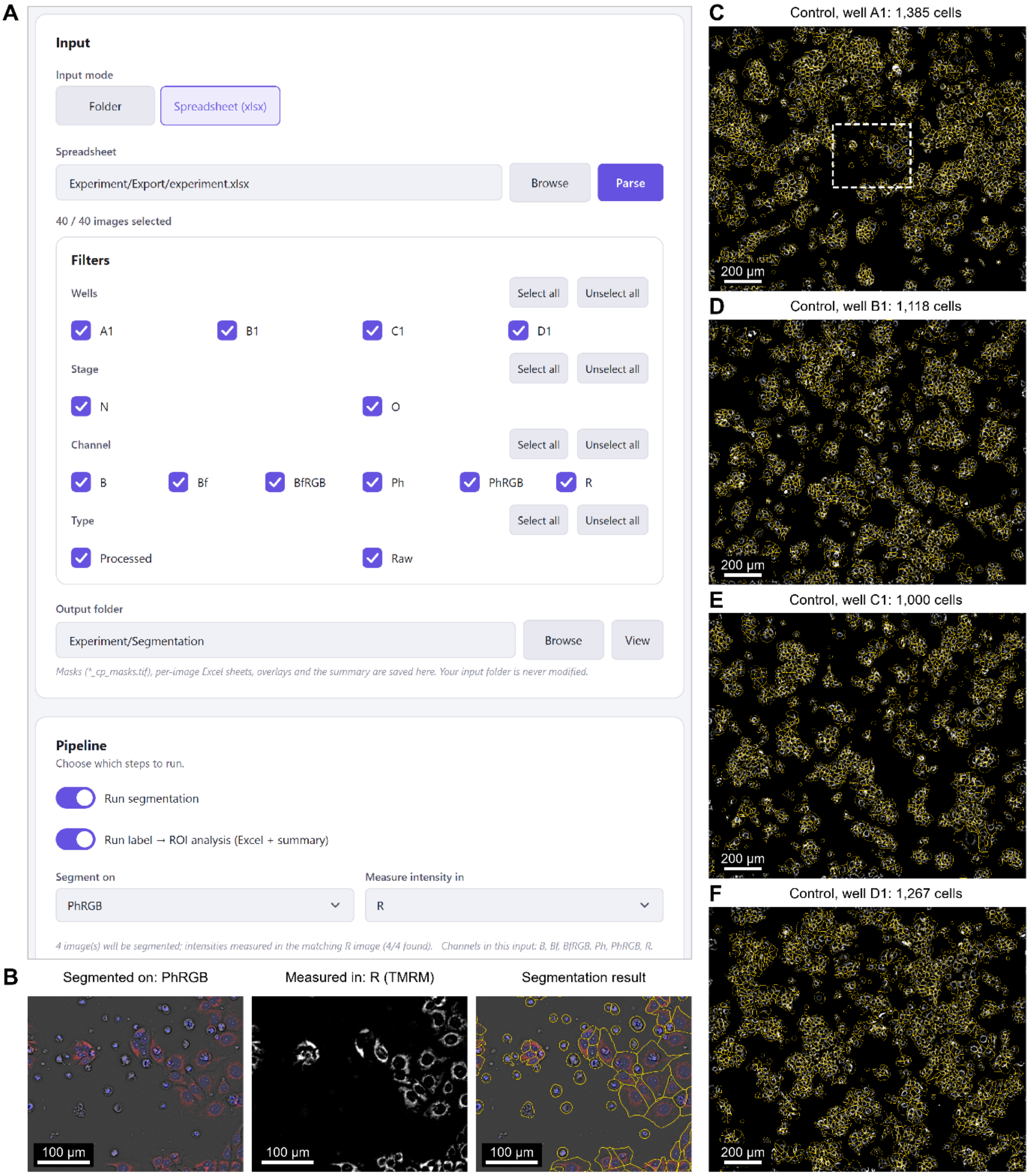



**G**

| Control well | Cells | Mean area (px) | Mean TMRM intensity per cell (A.U.) | Mean integrated TMRM intensity per cell (A.U.) |
| --- | --- | --- | --- | --- |
| A1 | 1,385 | 1,547 | 6.56 | 9,677 |
| B1 | 1,118 | 1,905 | 6.31 | 11,547 |
| C1 | 1,000 | 1,841 | 6.53 | 11,460 |
| D1 | 1,267 | 1,914 | 6.04 | 10,949 |

**Supplementary Figure 2: Batch segmentation from an experiment spreadsheet.**

**(A)** The Segmentation page of S2Q with an experiment spreadsheet as input. All 40 images listed in the spreadsheet were selected; the phase-contrast/fluorescence composite (PhRGB) of each well was selected for segmentation, and the matching red-channel (R) image was selected for intensity measurement. S2Q reports the channels found and the number of matching measurement images before processing. Segmentation and ROI analysis can be enabled separately; small or border-touching cells can be removed; and ‘Preview one image’ shows the result and the time per image before a full run. Folder names are placeholders. **(B)** Enlarged region of control well A1: left, the composite image used for segmentation; centre, the TMRM image used for intensity measurement; right, the segmentation result with cell outlines (yellow). **(C–F)** TMRM images of control wells A1 (C), B1 (D), C1 (E) and D1 (F), each showing cell outlines from the same batch run (yellow) and the number of cells in the field; cells touching the image border were removed and all TMRM images are shown with the same display range. **(G)** Per-well summary written by S2Q: number of cells, mean cell area, and mean TMRM intensity and mean integrated TMRM intensity per cell. One field was analysed per well, and images were acquired with the Spark Cyto imaging system. Scale bars, 100 µm (B) and 200 µm (C–F).

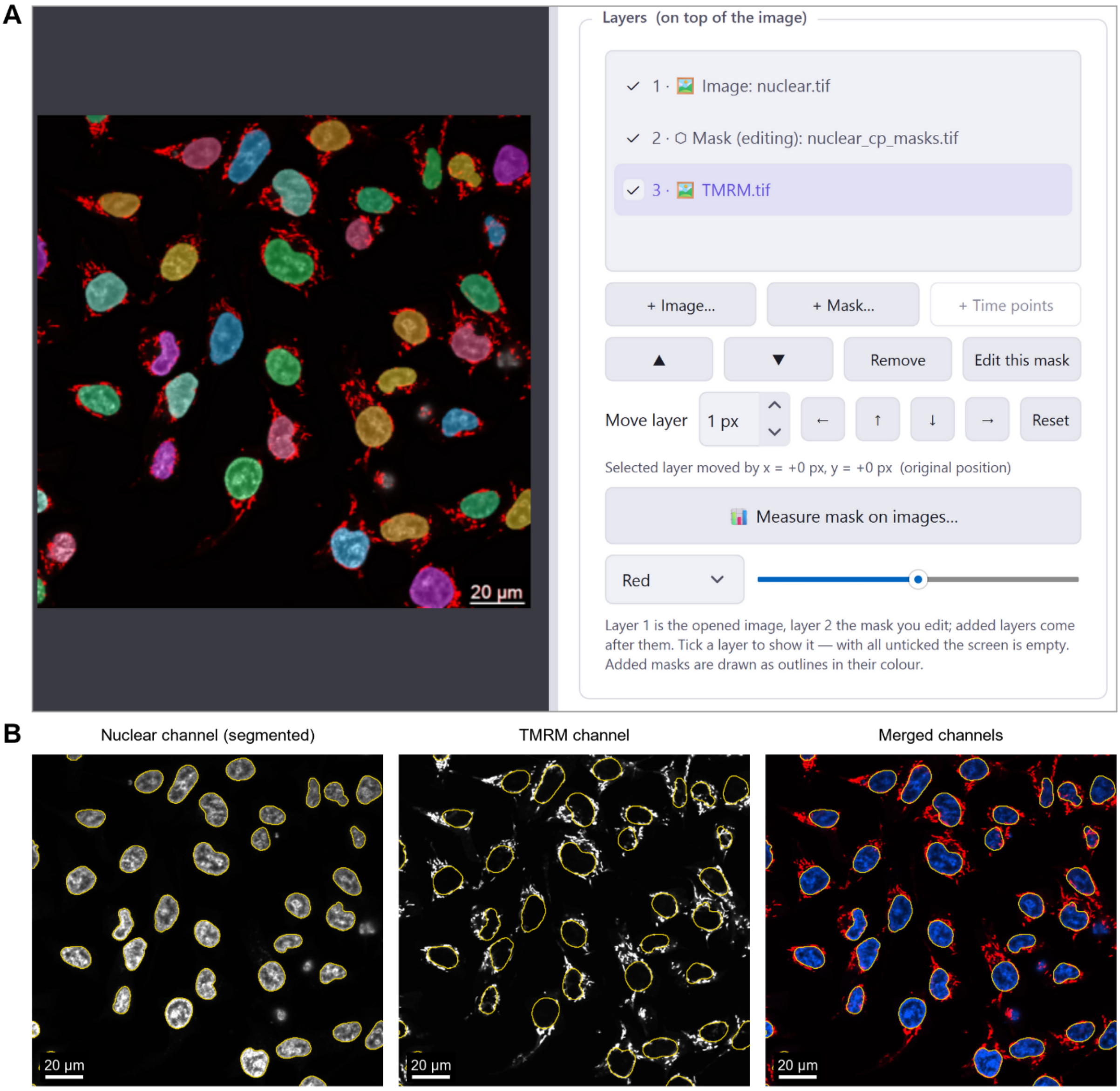


**Supplementary Figure 3: Measuring one mask on several images.**
**(A)** Correction editor with 38 nuclei segmented by Cellpose-SAM on the nuclear channel of a two-channel confocal field of control DLD1 cells, with the TMRM image added as a layer. **(B)** The same nuclear outlines (yellow) are applied to the nuclear channel, the TMRM channel and the merged image.

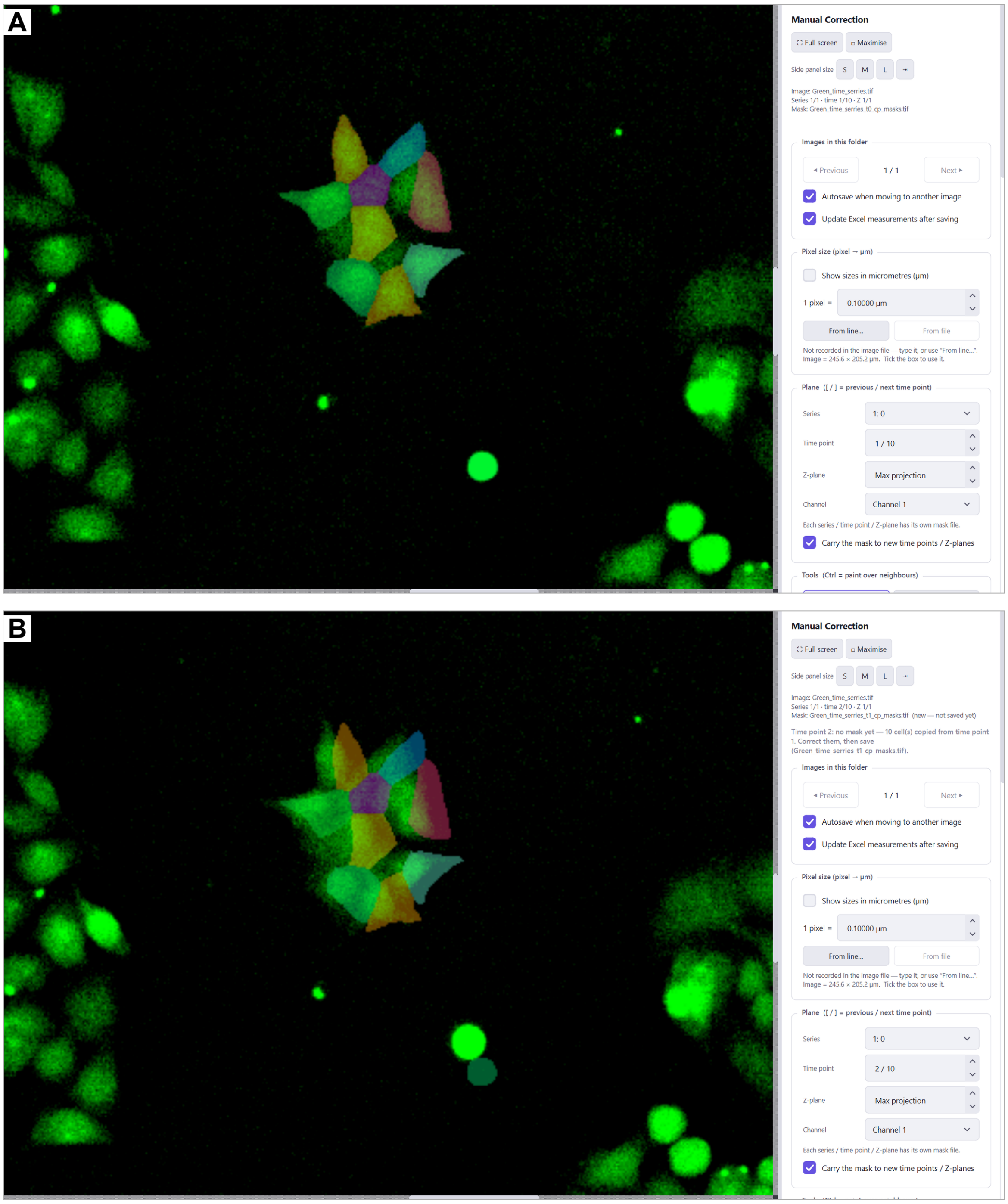



**Supplementary Figure 4: Correction of a time-lapse series. (A)** Time point 1 of a ten-frame time-lapse TIFF stack (example data distributed with S2Q) with its corrected mask of 10 cells. **(B)** Time point 2 has no mask yet, so the editor copies the 10 cells of time point 1 as the starting point for its correction, as indicated by the message in the side panel; the new mask is saved under its own file name for that time point. The Plane box selects the series, time point, and channel.

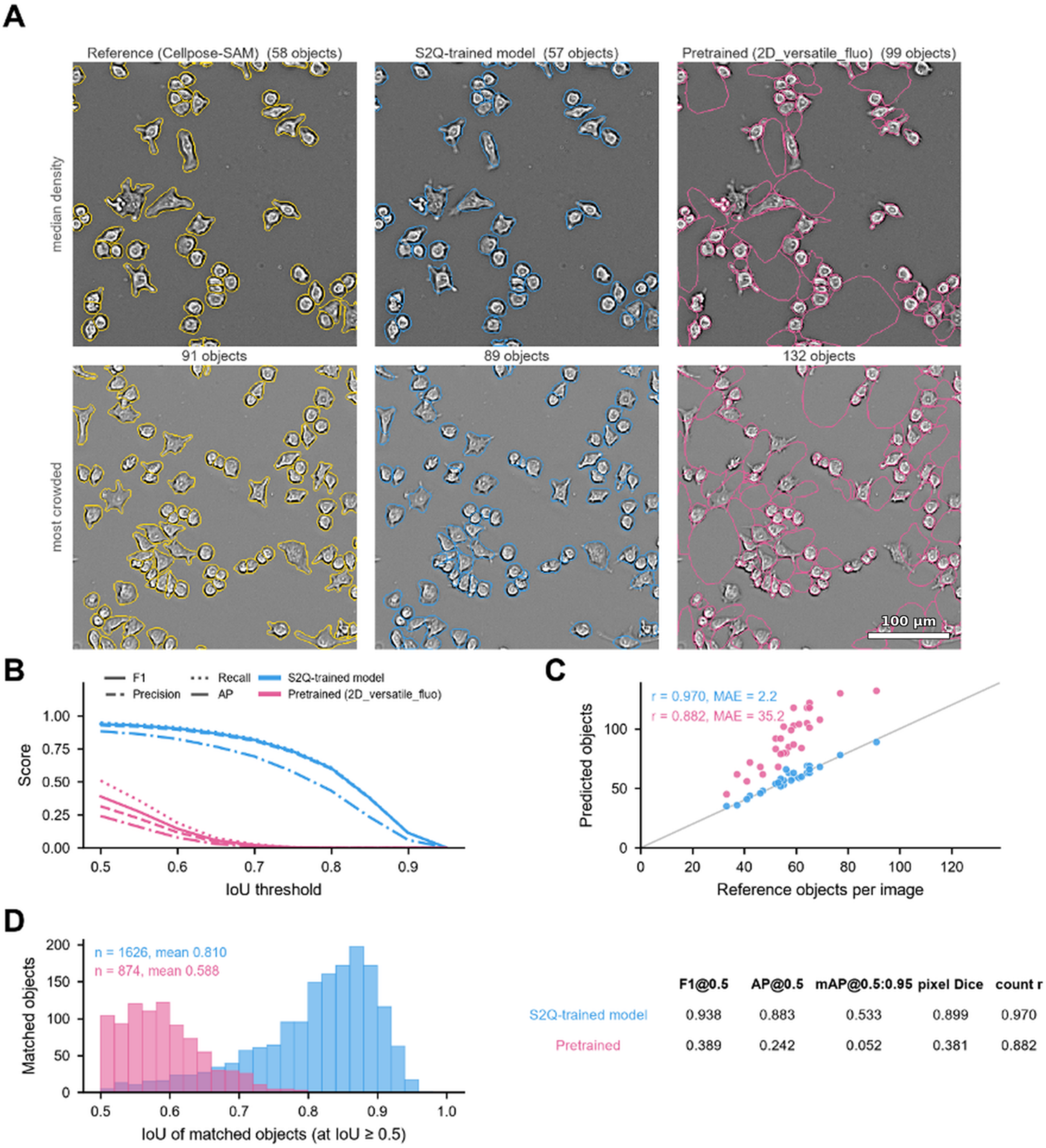


| | F1@0.5 | AP@0.5 | mAP@0.5:0.95 | pixel Dice | count r |
| --- | --- | --- | --- | --- | --- |
| S2Q-trained model | 0.938 | 0.883 | 0.533 | 0.899 | 0.970 |
| Pretrained | 0.389 | 0.242 | 0.052 | 0.381 | 0.882 |

**Supplementary Figure 5:** The custom model compared with the pretrained StarDist model. A StarDist model trained in S2Q on RAW 264.7 macrophage images and the pretrained 2D_versatile_fluo model were run on the same 30 held-out 512 × 512-pixel tiles and scored against the same reference masks, which were generated with Cellpose-SAM in S2Q rather than drawn by hand. **(A)** Two representative test fields, one with median cell density and one with high cell density, each shown with the reference mask, the trained-model prediction and the pretrained-model prediction (outlines). **(B)** Precision, recall, F1 and average precision against IoU threshold for both models, with objects pooled over the 30 tiles. **(C)** Predicted versus reference cell counts per image (n = 30; grey line, identity). r, Pearson correlation coefficient between predicted and reference counts; MAE, mean absolute error, the average absolute difference between predicted and reference counts per image. **(D)** Histogram of the IoU of matched objects (mean 0.81 for the trained model, 0.59 for the pretrained model). At an IoU threshold of 0.5 the trained model reached an F1 score of 0.94 and an AP of 0.88, whereas the pretrained model reached an F1 score of 0.39 and an AP of 0.24, over-segmenting the fields (99 and 132 objects against 58 and

91 in the reference). The pretrained model is a fluorescence model applied to phase-contrast images, which likely explains the difference.

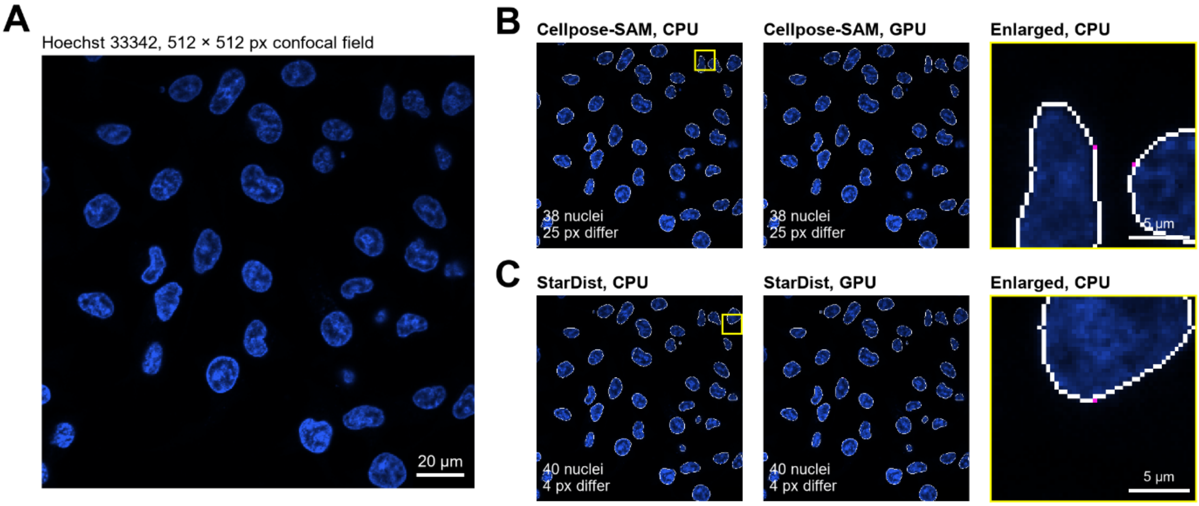


**Supplementary Figure 6: Agreement of nuclear masks obtained on the CPU and GPU. (A)** The 512 × 512-pixel confocal Hoechst 33342 field used for the segmentation-time benchmark of Figure 4. (B, C) Nuclear masks (white outlines) produced on the CPU and on the GPU with Cellpose-SAM **(B)** and StarDist **(C)** for the field in (A); pixels assigned differently by the two devices are drawn in magenta (25 pixels for Cellpose-SAM and 4 pixels for StarDist, out of 262,144). Cellpose-SAM detected 38 nuclei and StarDist 40 on both devices. Cellpose-SAM, Cellpose 4 on PyTorch 2.12; StarDist, 2D_versatile_fluo on TensorFlow 2.10.1. Scale bars: 20 µm (A) and 5 µm (enlargements).

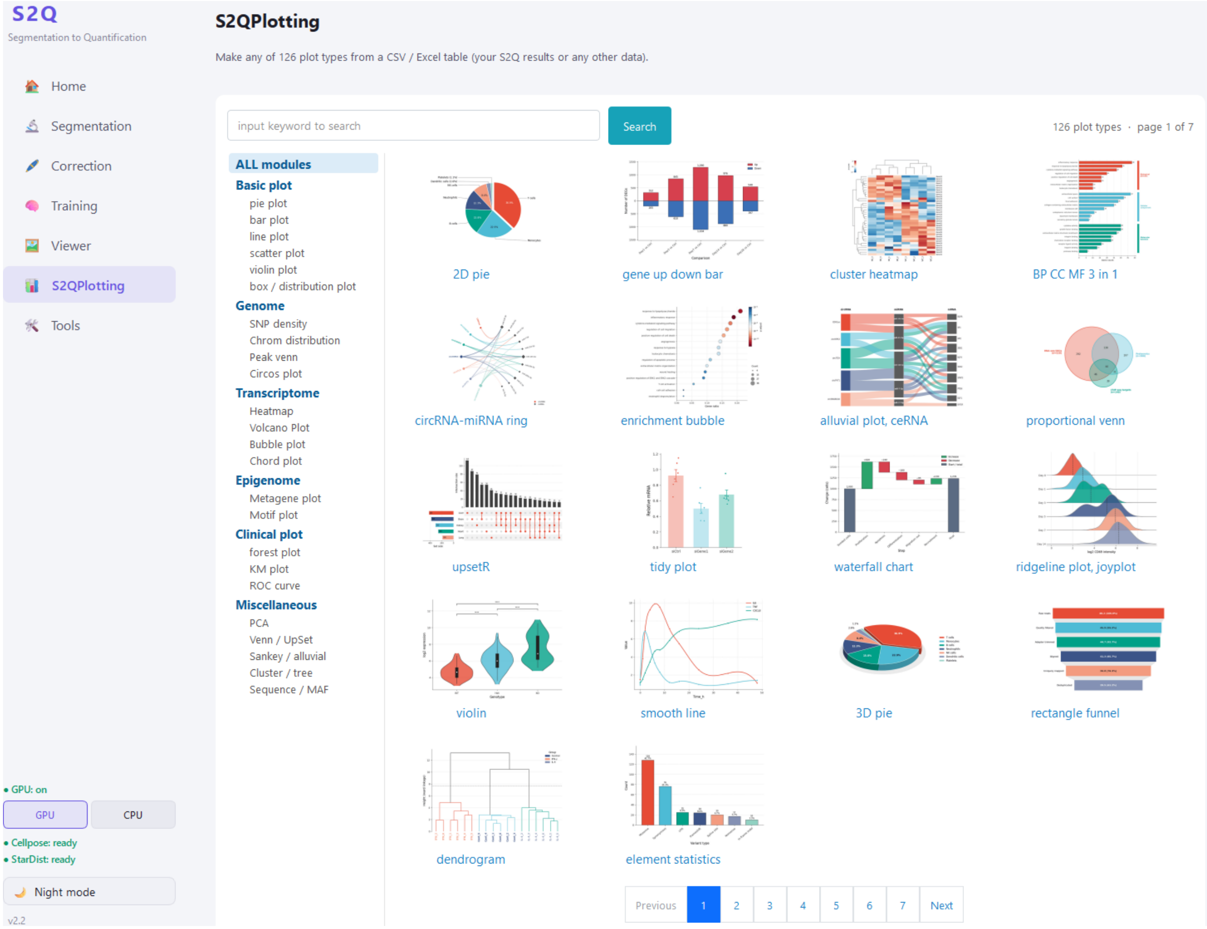


**Supplementary Figure 7: The S2QPlotting gallery.** The first of seven pages displaying 126 chart types, with keyword search and the module list (basic plots, genome, transcriptome, epigenome, clinical plots and miscellaneous). Clicking a thumbnail opens the plot in the editor with example data showing the expected table layout.

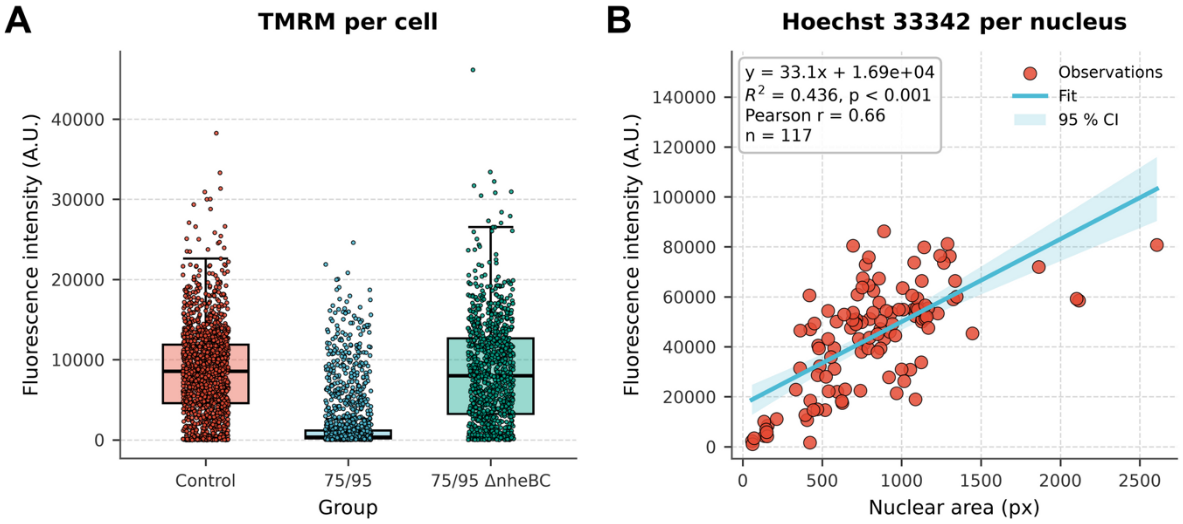


**C**

**S2QPlotting statistics for A (Test: Auto; Post hoc: Auto; α = 0.05)**

Kruskal-Wallis: H(2) = 1436.695, p = < 0.0001

-- Test --

| Test | Statistic | df | p | Significance | Effect size |
| --- | --- | --- | --- | --- | --- |
| Kruskal-Wallis H | 1437 | 2 | 0 | **** | $ε^2$ = 0.349 |

-- Post hoc: Dunn (Holm) --

| Comparison | Median diff. | z | p (adjusted) | Significance |
| --- | --- | --- | --- | --- |
| Control vs 75/95 | 8243 | 34.16 | 3.05e-255 | **** |
| Control vs 75/95 ΔnheBC | 580.8 | 0.9738 | 0.3302 | ns |
| 75/95 vs 75/95 ΔnheBC | -7663 | -29.49 | 7.97e-191 | **** |

-- Descriptive statistics --

| Group | n | Mean | SD | SEM | 95% CI low | 95% CI high | Median | Q1 | Q3 | Min | Max |
| --- | --- | --- | --- | --- | --- | --- | --- | --- | --- | --- | --- |
| Control | 1496 | 8601 | 5571 | 144 | 8319 | 8884 | 8577 | 4568 | 1.187e+04 | 0 | 3.828e+04 |
| 75/95 | 1617 | 1932 | 3667 | 91.18 | 1753 | 2111 | 333.3 | 197 | 1168 | 19.67 | 2.46e+04 |
| 75/95 ΔnheBC | 1002 | 8480 | 6362 | 201 | 8086 | 8875 | 7996 | 3239 | 1.267e+04 | 6.667 | 4.615e+04 |

-- Normality (Shapiro-Wilk) --

| Group | n | W | p | Normal? |
| --- | --- | --- | --- | --- |
| Control | 1496 | 0.9631 | 4.77e-19 | no |
| 75/95 | 1617 | 0.5565 | 2.68e-53 | no |
| 75/95 ΔnheBC | 1002 | 0.9409 | 1.56e-19 | no |

-- Equal variances (Brown-Forsythe / Levene, median) --

| Test | Statistic | p | Equal? |
| --- | --- | --- | --- |
| Brown-Forsythe | 342.8 | 2.05e-138 | no |

Notes:

- Auto: not normal (Shapiro-Wilk), unequal variances (Brown-Forsythe) → Kruskal-Wallis.
- α = 0.05. ns p ≥ α, * p < 0.05, ** p < 0.01, *** p < 0.001, **** p < 0.0001.

**Supplementary Figure 8: Statistical analysis in S2QPlotting.** **(A)** Integrated TMRM intensity per cell for one field per condition (Control, 75/95 and 75/95 ΔnheBC), drawn with S2QPlotting. **(B)** Integrated Hoechst 33342 intensity against nuclear area for 117 DLD1 nuclei, segmented with Cellpose-SAM in S2Q, with the least-squares line and its 95% confidence band (Pearson $r = 0.66$, $R^2 = 0.44$, $n = 117$). **(C)** The statistical output produced by S2QPlotting for (A) with Test = Auto: it identified the data as non-normally distributed (Shapiro–Wilk) and having unequal variances (Brown–Forsythe) and chose the Kruskal–Wallis test with Dunn’s post hoc test (Holm correction), reporting effect sizes and the results table, which can be copied or exported as CSV or Excel. The cells were obtained from a single field per condition and are not independent replicates, so the panel demonstrates the automatic selection of a test rather than a biological comparison.

**Supplementary Table 1: Per-cell measurements exported by S2Q**

| **Measurement** | **Definition** |
| --- | --- |
| Label | Object index in the label mask |
| Area | Number of pixels in the object |
| Integrated density | Mean gray value × area |
| Mean gray value; Standard deviation; Median; Modal gray value; Min & max gray value | Statistics of the pixel intensities within the object |
| Skewness; Kurtosis | Third and fourth standardised moments of the pixel intensities |
| Centroid | Geometric centre (x, y) |
| Center of mass | Intensity-weighted centre (x, y) |
| Perimeter | Object perimeter |
| Bounding rectangle | x, y, width and height of the bounding box |
| Area fraction | Area / bounding-rectangle area |
| Fit ellipse | Major and minor axis lengths and angle (ImageJ convention) |
| Shape descriptors | Circularity ($4\pi \cdot \text{area}/\text{perimeter}^2$) and solidity (area/convex area) |
| Feret's diameter | Maximum caliper diameter |
| Stack position | Image plane index |
| Area ($\mu m^2$); Perimeter, Feret's diameter, Major and Minor axis (μm); Centroid X/Y (μm); Pixel size (μm/px) | Calibrated values, added when a pixel size is set |
